# How stochastic damage and juvenile growth shape Type I, II and III survivorship

**DOI:** 10.64898/2026.12.05.771470

**Authors:** Joshua Sangwan, ADJ Overall

## Abstract

Individuals exposed to the same environmental hazards may nevertheless die at substantially different ages. Here, we extend Medawar’s test-tube analogy to explore how simple modifications to a stochastic process of damage can give rise to the three idealised survivorship curves. We develop a model in which individuals accumulate damage through successive knocks until their health reaches a fixed threshold of mortality. Despite similar mean lifespans, the coefficients of variation in age at death were 0.11 where 80 knocks were required for death and 0.98, where a single knock was lethal. An interesting consequence of buffering individuals against environmental hazards was the emergence of phenotypic variation relevant to mortality. By allowing individuals to gain health prior to maturity, Type III survivorship could also be produced without altering the probability or magnitude of damage with age, although it proved difficult to reproduce steep declines in survivorship at both early and late ages. Fitting the model to data from Swedish women (2023) and the Hadza of Tanzania yielded estimates of 47 knocks and one knock, respectively, whilst several combinations of damage probability and fatal hit counts were consistent with survivorship in *Hydra vulgaris*. In *Phlox drummondii*, similar fitted survivorship curves were obtained despite considerably different estimates of initial reserve (0.31 and 0.91). Although the model did not adequately reproduce several features of empirical survivorship, departures from the idealised curves may themselves be of biological interest. Whilst this article is mainly concerned with the plasticity of survivorship, it remains to be explored how variation in health might also give rise to variation in reproductive success. In short, under the damage model presented, variation in lifespan may not reflect variation in health.

## 2 Introduction

In Peter Medawar’s 1952 essay on “An Unsolved Problem of Biology”, we are asked to imagine a population of test tubes that, in any one month, experience a 10% chance of breaking (Medawar, 1952, pp. 15–16). A population experiencing a constant rate of mortality results in an exponential decline in numbers. If the losses are replaced, to maintain a constant population size, the standing population at any time will be composed of many young and few old. Such a population is referred to as a Type II population and is approximated by some wild chimpanzee populations (Overall and Faragher, 2019). The logarithm of the exponential decay produces a straight diagonal line, the slope of which can be altered by adjusting the mortality rate. Captivity can change survivorship across ages, as comparisons of wild and captive chimpanzees show (Che-Castaldo et al., 2021). The survival curves in Altschul et al. (2018, Fig. 1) show higher survivorship in the captive group across most of the lifespan. Such curves characterised by low mortality until relatively late life are referred to as Type I, and are most extreme amongst modern industrial human populations (Overall and Faragher, 2019; Wilmoth and Horiuchi, 1999). Returning to Medawar’s test tube analogy, a Type I population would emerge had a carpet been laid in Medawar’s lab and the test tubes only suffered a decline in integrity with each drop. The carpet introduces a buffer such that each test tube can now withstand a certain number of knocks before finally succumbing to mortality. Mammals that already have low mortality and long lifespans in the wild tend to gain less in terms of longevity in captivity (Tidière et al., 2016). One interesting outcome that arises with this simple comparison, between harsh environmental hazards dictating mortality vs a buffered mortality, is the emergence of “health” variance within the latter Type I population, where “health” is a phenotype that influences probability of death. In a pure Type II population, where death is random, phenotypic variance may exist, but as it does not influence probability of death it does not constitute “health” and phenotypic variance is independent of health. In a Type I population, individuals accrue differences in the number of “knocks” they have endured, and consequently differ in their susceptibility to subsequent damage.

**Figure 1.**
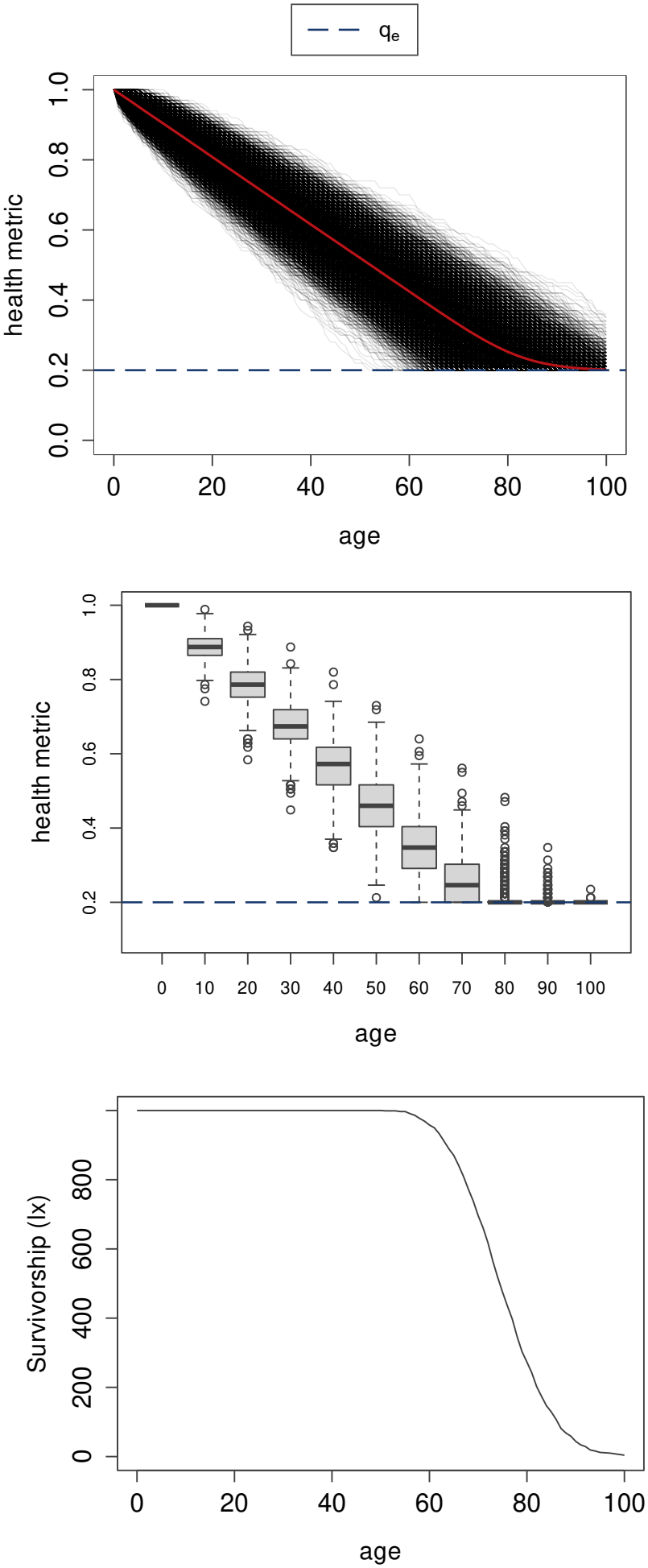
Health and survivorship under a flat-threshold binomial damage model. The top panel shows individual health trajectories in black and mean health in red for the Type I simulation (10,000 individuals, *δ* = 0.01, and 80 hits to death). The middle and bottom panels use a separate run of 1,000 individuals with *δ* = 0.01125. The middle panel shows health distributions at 10-year intervals. Median health falls with age, while the spread initially widens and then narrows as more individuals reach the death threshold. In the top and middle panels, individuals are plotted at the threshold after death. The bottom panel shows the number still alive at each age. The dark blue dashed lines mark the fixed death threshold *q*_*e*_. Despite mean lifespans of 84 and 83 years, the coefficients of variation were 0.11 and 0.98, respectively (Figure 2).

From an evolutionary perspective, Type I and Type II populations were late arrivals, requiring greater parental investment to buffer offspring against early mortality. Early life forms, being simple, single-celled organisms whose physiology would have evolved to maintain their cellular integrity for long enough to reproduce (Kirkwood, 1977), would have displayed a very different type of survivorship. It could be envisaged that such early organisms lived close to a critical threshold of survival, where life is precarious and longevity improbable. For organisms such as these, it would pay to invest in the quantity of descendants rather than their quality (MacArthur and Wilson, 1967; Stearns, 1992). With little investment in individual offspring, mortality amongst the young would be particularly high (Pianka, 1970) and phenotypic variation would have existed amongst offspring, some more likely to perish earlier than others so mortality amongst those remaining would decline with age (Vaupel and Yashin, 1985). The resulting survivorship pattern for these organisms is described as Type III (Deevey, 1947) and can also be seen in more complex, derived organisms such as trees and invertebrates.

As organisms evolved protective physiologies and behaviours, alternative survival and reproductive strategies would have emerged. Where mortality amongst offspring is high, selection will favour the evolution of parental care (Klug and Bonsall, 2010). Where investment in offspring quality increases, their probability of surviving to maturity, sufficiently to compensate for producing fewer offspring, could be favoured. In terms of health, offspring may no longer start life so precipitously close to the survival threshold. However, where environmental hazards such as predation remain sufficiently severe, mortality will still occur largely independently of age, where survivorship approximates a Type II. When organisms are further buffered against environmental hazards through greater investment in physiological and molecular protection, injuries and infections need not be immediately lethal but instead contribute to a cumulative decline in health, giving rise to a Type I survivorship.

For simplicity, Medawar (1952) assumed that all test tubes, old and new, were phenotypically mature. However, in several wild primates, the rate of mortality is relatively high during infancy, relative to their juvenile years (Bronikowski et al., 2011). Continuing the analogy, individuals start with a smaller buffer and gain protection as they mature. So, to push the test tube analogy to its limits, a Type III population of test tubes would require premature test tubes; for example, straight from the kiln, where they are initially highly vulnerable to breakage, but become less so as they cool to maturity. The analogy here is purely illustrative. Modelling such a population simply requires that the initial “health” of all offspring, unlike Type I and II populations, lie just above the death threshold. The probability of a drop stays constant throughout the age range, but a single drop is initially lethal. An initial requirement for the model is that, each time the test tube avoids being dropped, it cools a little and its “health” increases away from the threshold of mortality. Here, species are playing the numbers game in the hope that enough offspring will survive the initial hostility of their environment. The offspring are economically produced and suffer huge initial losses, whereby the mortality rate is initially extremely high and gradually declines as the survivors mature and become better able to tolerate environmental hazards.

Medawar’s initial thought experiment was designed to illustrate how a population of entities with a purely stochastic mechanism of mortality results in an age-structured population: one that declines in number with age, without the need for any complex control on the ageing of the population. What we have aimed to do here, is simply extend this logic to the other population Types (I and III) again with nothing more than a simple modification of the binomial sampling process. While the maintenance of such populations depends on their reproductive behaviour (i.e., age distribution of reproductive output *m*_*x*_), here we focus solely upon the potentially plastic survivorship curves (*l*_*x*_). The rationale for assuming that survival and mortality distributions of a population are at least partially plastic is the often dramatic changes observed when wild populations are brought into captivity (Che-Castaldo et al., 2021). Given the parsimony of the binomial sampling process, a model of survivorship plasticity should be a baseline against which more complex mechanisms of ageing can be considered. Including mutation accumulation, antagonistic pleiotropy and the disposable soma theory (Kirkwood and Austad, 2000).

The same simple rules for damage and juvenile growth might account for differences in survivorship amongst populations through variation in the parameters alone. To explore this possibility, we employed Markov chain Monte Carlo (MCMC) to estimate the parameters from empirical survivorship curves and examined which features the model could reproduce. Survivorship can be measured for a population, whilst health, damage and growth are harder to observe in individuals. We therefore also examined how much could be inferred about these processes from survivorship alone and whether different combinations of parameters could give rise to much the same curve. Departures from the observed curves may themselves be informative, revealing the limitations of these simple assumptions.

## 3 Methods

### 3.1 The damage model

Individuals can experience the same environmental hazards without suffering the same consequences. Returning to Medawar’s test tubes, two initially identical tubes may remain intact despite one having been dropped five times, and the other having never been dropped. The former, however, can withstand fewer subsequent knocks. This can be observed with health metrics such as frailty, where considerable variation can be observed amongst individuals of similar age (Rockwood et al., 2011). We assign each test tube a health score, *H*, representing its physical integrity. Each knock reduces health, until a fixed threshold, *q*_*e*_, is reached or crossed. The distance between its current health and this threshold represents its remaining reserve (i.e., for simplicity, we only consider an increase in reserve for Type III populations that are initially of low reserve). To explore how variation in health arises through damage alone, we initially assume that individuals start at the same health, which we use as the unit of health (*H*_0_ = 1). The probability and magnitude of damage remain constant with age. Each individual faces *m* independent opportunities for damage per year, each with probability *q*. The number of damage events, *K*_*t*_, is therefore binomial. If each hit reduces health by *δ*, then

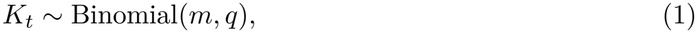

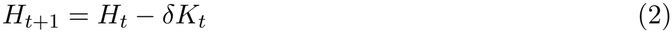

Although all individuals begin with identical health, the number of hits they receive can differ. The expected annual loss in health, λ, and its variance, *σ*^2^, are given by

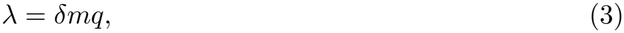

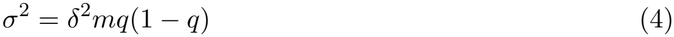

As successive yearly draws are independent, without accounting for mortality selection, the mean accumulated damage increases as *λt*, and its variance as *σ*^2^*t*. Whilst the mean accumulated loss in health increases linearly with time, its standard deviation increases with the square root of time. The mean accumulation can be thought of as the march towards death and its standard deviation as the wobble around this march. Their ratio is therefore

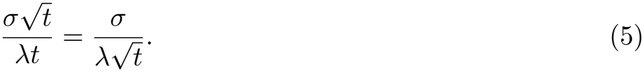

Although absolute variation in health increases, it becomes progressively smaller relative to the mean accumulated damage.

To relate this variation in health to variation in lifespan, let *d* = *H*_0_ *− q*_*e*_ be the initial state of reserve. Lifespan is the time taken for an individual’s health to first reach or cross the death threshold, referred to as the first-passage time. A similar principle underlies this vitality model (Li and Anderson, 2009). At the mean rate of health loss, the expected age at death, *T*, is approximately

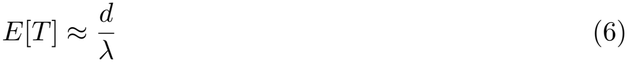

Substituting for the standard deviation for health,

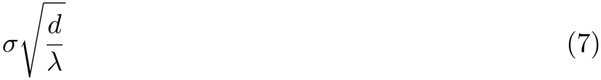

At this age, the standard deviation of unrestricted health trajectories is 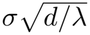. Dividing this spread in health by the mean annual loss converts variation in health into variation in age at death:

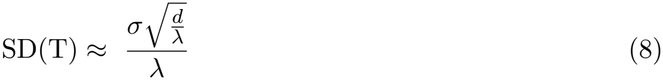

To compare variation in lifespan between populations with different mean lifespans, we use the coefficient of variation,

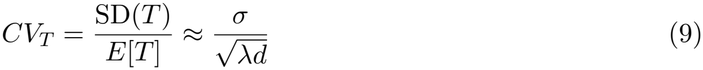

Substituting the mean and variance of annual health loss from Equations (3) and (4) gives

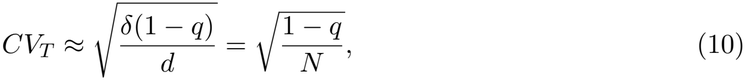

where *N* = *d/δ* is the number of hits required for death, assuming the initial reserve is an exact multiple of the hit size. For a given probability of damage, individuals capable of withstanding many small hits can therefore accumulate differences in health whilst exhibiting relatively little variation in lifespan. We can now ask whether the same damage process can produce a Type II population. Setting *H*_0_ = 1, *q*_*e*_ = 0.2 and *δ* = 0.01, an individual requires 80 hits to reach the death threshold. Increasing *δ* to 0.8 makes the first hit lethal. By reducing *q*, we can maintain a similar mean lifespan whilst changing the number of hits required for death.

To extend this idea to Type III populations requires some changes. Type III survivorship is characterised by high early mortality, followed by lower mortality among the survivors. An example would be a newly emerged oak seedling with shallow roots that may succumb to a short dry spell, while an established sapling may withstand the same dry spell (Padilla and Pugnaire, 2007). Returning to Medawar’s analogy, the test tubes can be thought of as just coming out of the kiln and are particularly vulnerable to a knock. As the tubes cool, their capacity to withstand subsequent knocks increases. Once they reach ‘room temperature’, they gain no further protection. We refer to this point as maturity, *M*_*t*_.

Unlike in our previous model, individuals begin with health just above the death threshold. We update each living individual’s health once per simulation step. At each step, *K*_*t*_ records whether that individual takes a hit.

Before maturity, an individual either loses *δ* units of health with probability *q*, or gains *g* units of health with probability 1*− q*. We consider an individual mature from the first step in which its health reaches *H*_*max*_. Let *M*_*t*_ = 1 if an individual has reached maturity by the start of step *t*, otherwise *M*_*t*_ = 0. Health is therefore updated as

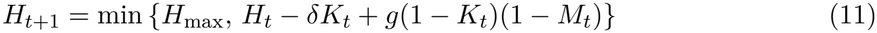

An individual dies if *H*_*t*+1_ *≤ q*_*e*_. Thus, a hit is lethal when the remaining reserve, *H*_*t*_ *− q*_*e*_ is less than or equal to *δ*. Before maturity and away from the upper health limit, the expected change in health per step is therefore

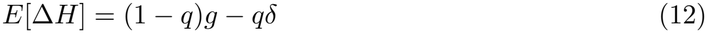

A set of example parameter values of *H*_0_ = 0.21, *q*_*e*_ = 0.2, *H*_max_ = 1 and *δ* = 0.01 create a scenario where a single hit is initially lethal. However, given a health gain of *g* = 0.012 and *q* = 0.5, individuals can accumulate sufficient reserve to withstand subsequent hits. Thus, mortality can decline while the probability and magnitude of damage remain unchanged. When individuals reach maturity they can no longer gain health, and so become subject to the damage-only process described earlier (e.g., enter a Type I survival regime).

### 3.2 Variation in health and lifespan

We can further ask what happens to the individuals still alive. Consider two-tubes of the same age: if one has taken more knocks, how much further can it fall before it breaks? To quantify variation in health amongst survivors, the coefficient of variation (CV) was calculated at each age.

For the Type III analysis, the loss per hit was increased from 0.01 to 0.013, with all other parameters held constant.

Of greater biological interest is whether variation in health corresponds to variation in remaining lifespan. An individual may be in poorer health than another of the same age, yet both may have sufficient reserve to withstand several subsequent knocks. Rather than considering mortality over a single interval, we therefore examined the covariance between health and remaining lifespan.

At simulation steps 50, 200, 600 and 1, 000, we recorded the health and remaining lifespan (age at death minus current age) of surviving individuals across 20 simulations (random seeds 1–20). Covariance was calculated separately for all survivors, immature individuals and mature individuals. At maturity, individuals have a remaining reserve of 0.8 and require 62 hits with *δ* = 0.013 to cross *q*_*e*_. Given a probability of damage of 0.5 per step, their expected remaining lifespan is 124 simulation steps.

### 3.3 Fitting the model to empirical data

Given the distribution of ages at death within a population, to what extent can we infer the underlying process of damage? We started with the number alive at each recorded age. The difference between successive counts provides us the number of deaths in each interval. For Sweden, the Hadza and *Hydra*, we estimated the probability of a hit and the number of hits required to reach or cross *q*_*e*_. For *Phlox drummondii*, we estimated initial reserve, hit probability, hit size, and the size of health gains before maturity.

We scaled the life table for 2023 Swedish women (Statistics Sweden, 2026) to 1,000 individuals and the fitted Hadza survivorship curve (Gurven and Kaplan, 2007, Eq. 2 and Table 2) to 706. The relative weighting observations within these fits therefore depends upon the representation of the original data. For the *Hydra vulgaris*, we used the initial and final counts for cohort P1 (Schaible et al., 2015, Table 1), with six natural deaths among 115 animals over 56 months, excluding accidental deaths. The *Phlox* fit used a teaching-table transcription of the life table in Leverich and Levin (1979, Table 1), with grouped age intervals and the terminal zero recorded at day 362.

**Table 1:**
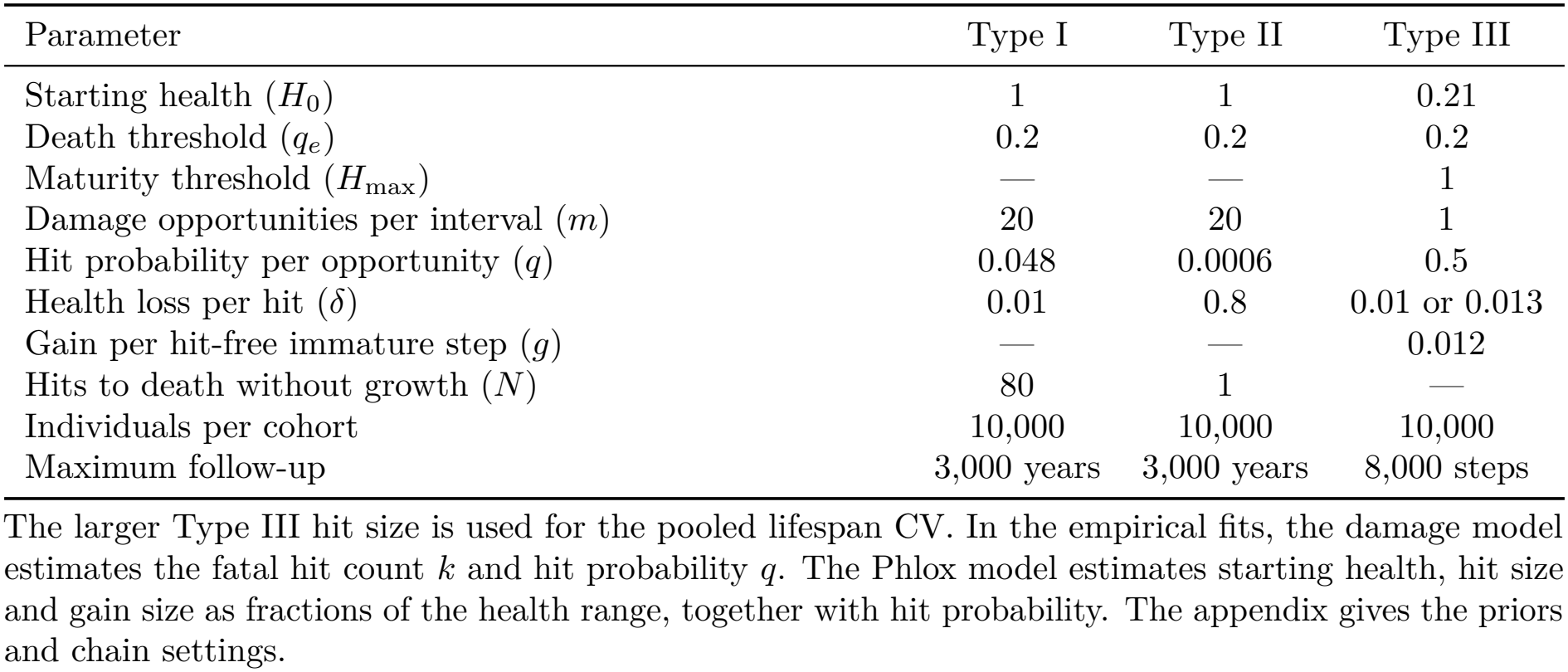
Parameters for the survivorship simulations in R, with health expressed on the scale where damage-only individuals start at 1. Each Type III step allows one hit or, before maturity, one gain.

For each set of parameter values we calculated the probability of dying in each interval and of surviving to the final recorded age. In turn, these probabilities were used to calculate a multinomial log-likelihood of the observed or reconstructed survival data. The Appendix describes the priors and fitting procedure and provides the R code and chain traces.

Two Metropolis–Hastings chains (Hastings, 1970) were used to explore the parameter space for each population, starting from different initial parameter values, to assess the extent to which similar survivorship curves could be obtained from different parameter estimates. Each chain consisted of 10, 000 iterations, with the first 5, 000 discarded as burn-in.

## 4 Results

### 4.1 Types I and II

### 4.2 Type III

Mortality can decline while the probability and magnitude of damage remain unchanged. Thus, despite all individuals leaving the ‘kiln’ with the same starting health, their health begins to differ as they experience different knocks.

Although the given model can produce high early mortality characteristics of Type III and a late decline characteristic of Type I, it proved difficult to reproduce both steep declines within the same survivorship curve (Figure 3).

### 4.3 Variation in Health

In Figure 4, we compare the coefficient of variation in health amongst surviving individuals of the three population types. Within the simulated Type II population, the first knock is lethal therefore there is no variation in health amongst survivors. In the Type I population, variation in health initially increases as individuals accumulate different numbers of knocks, but subsequently declines as individuals die. Within Type III populations, the simulation shows that variation in health emerges early in life as individuals both gain and lose health, which then progresses much as the Type I simulation, but more erratically due to the fewer number of individuals entering this population regime. The Type I simulation rose to a CV of *≈* 0.21 before declining. In Type II, the CV remained zero, as a single knock was lethal, leaving all surviving individuals with their initial health. The model shows that Type III health varied among survivors, including in early life. With larger damage increments (*δ* = 0.013) Type III CV of age at death across the 20 pooled simulations was 4.3.

### 4.4 Health and remaining lifespan

With the larger hit size (*δ* = 0.013), the covariance was positive among immature individuals at all four simulation steps in all 20 runs. Reducing the hit size reversed the sign of the covariance among immature individuals at the three later checkpoints, while healthier mature individuals tended to live longer.

Of the 200,000 individuals across all 20 replicates, 87 reached maximum health between simulation steps 352 and 3,587. They then lived for another 97 to 156 steps, with a mean of 123.

Age at maturity appeared to have little relationship with the time afterwards (*Cov*(*X, Y* )of 120.24 steps^2^, Pearson’s *r* = 0.018).

### 4.5 Empirical data

For Sweden, both runs centred upon an estimate of 47 hits to death. The model approximated the high survivorship characteristic of a Type I population but underestimated the rate of decline in survivorship at older ages. For the Hadza, both chains favoured a single lethal hit, but failed to account for the high early mortality and subsequent decline in survivorship after age 70. For the *Hydra vulgaris*, many combinations of fatal hit count and probability were consistent with the small observed decline in survivorship. For the *Phlox drummondii*, the two simulations gave similar survivorship curves, despite substantially different median estimates of standardised initial reserve (0.31 and 0.91). Neither adequately reproduced the period of low mortality or the subsequent decline in survivorship late in life. With the chains for *Phlox drummondii* remaining in different regions of parameter space (see Appendix), the shaded bands in Figure 7 cannot be considered a complete account of uncertainty.

## 5 Discussion

We set out to explore whether simple extensions of the random model of mortality, presented by Medawar in 1952, could generate the range of survivorship curves observed and identify what these parsimonious models tell us about the requirements for transitioning from one population type to another, for example the proposed transition in humans from ancestral hunter-gatherer life-histories (Type II/Type I) to modern, industrial populations (Type I) (Overall and Faragher, 2019) or from wild to captive populations (e.g., chimpanzees; see Altschul et al., 2018, Fig. 1). With Type I populations, individuals start with the same health, and withstand many small knocks before reaching the death threshold. Adopting Medawar’s test tube analogy (Medawar, 1952), two tubes can endure a different number of knocks by a given age, yet break at similar ages. Equation (5) shows that variation in accumulated damage becomes smaller relative to its mean as the ‘march’ towards death increasingly outweighs the ‘wobble’. In the Type II simulation, all surviving individuals retain their initial health state (*H*_0_), even though their ages at death can be quite different. Despite similar mean lifespans, the CVs of age at death were 0.11 and 0.98, respectively (Figure 2). Thus, considerable variation in lifespan need not be accompanied by variation in health, and variation in health can coexist with relatively little variation in lifespan.

**Figure 2.**
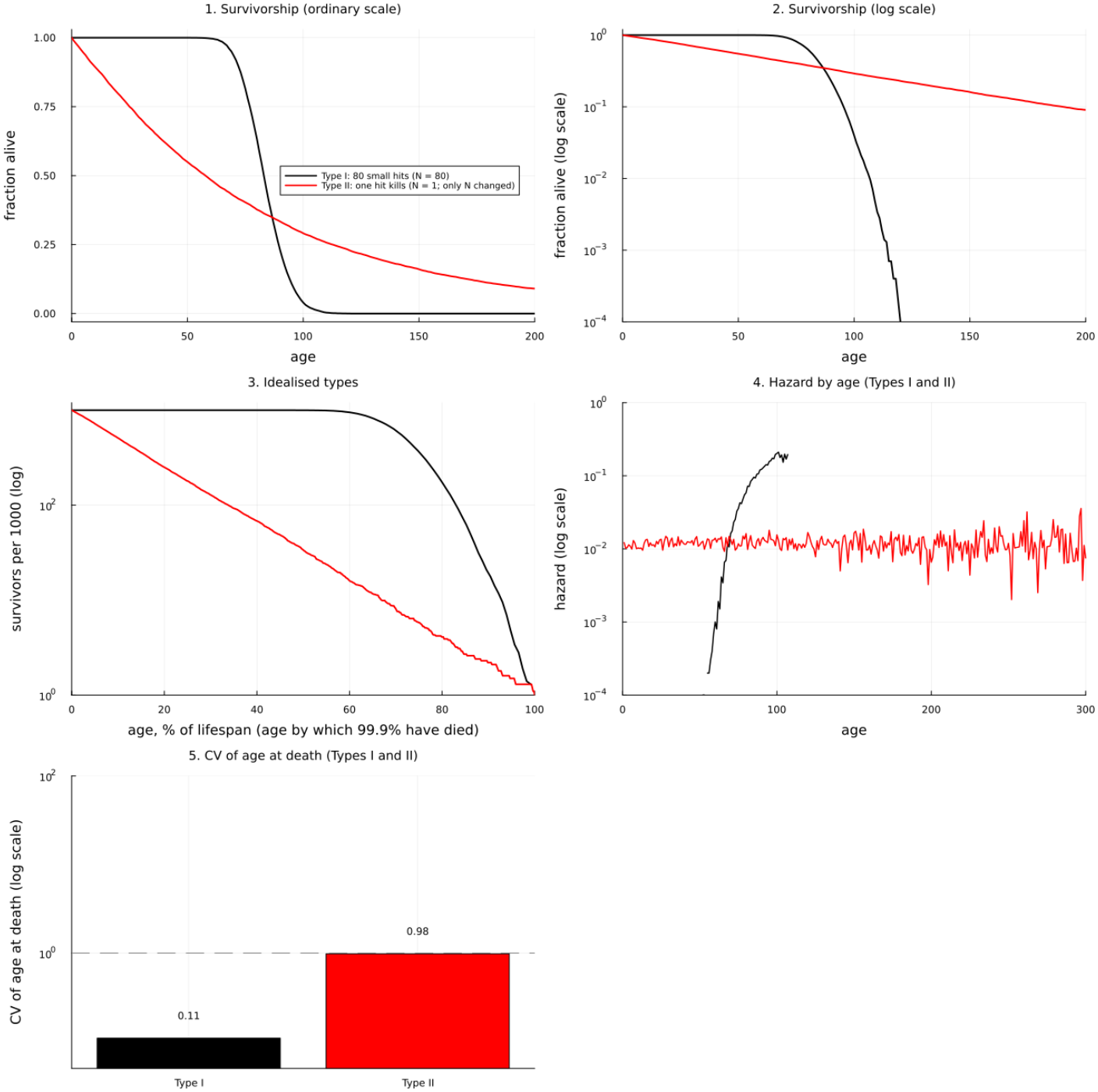
Black denotes Type I (80 small hits to death) and red denotes Type II (one lethal hit). Panels 1 and 2 show survivorship on ordinary and logarithmic scales. Panel 3 shows survivors per 1,000 against age as a percentage of the age at 99.9% mortality. Panels 4 and 5 show annual death probability and the coefficient of variation in age at death, respectively, on logarithmic scales.

**Figure 3.**
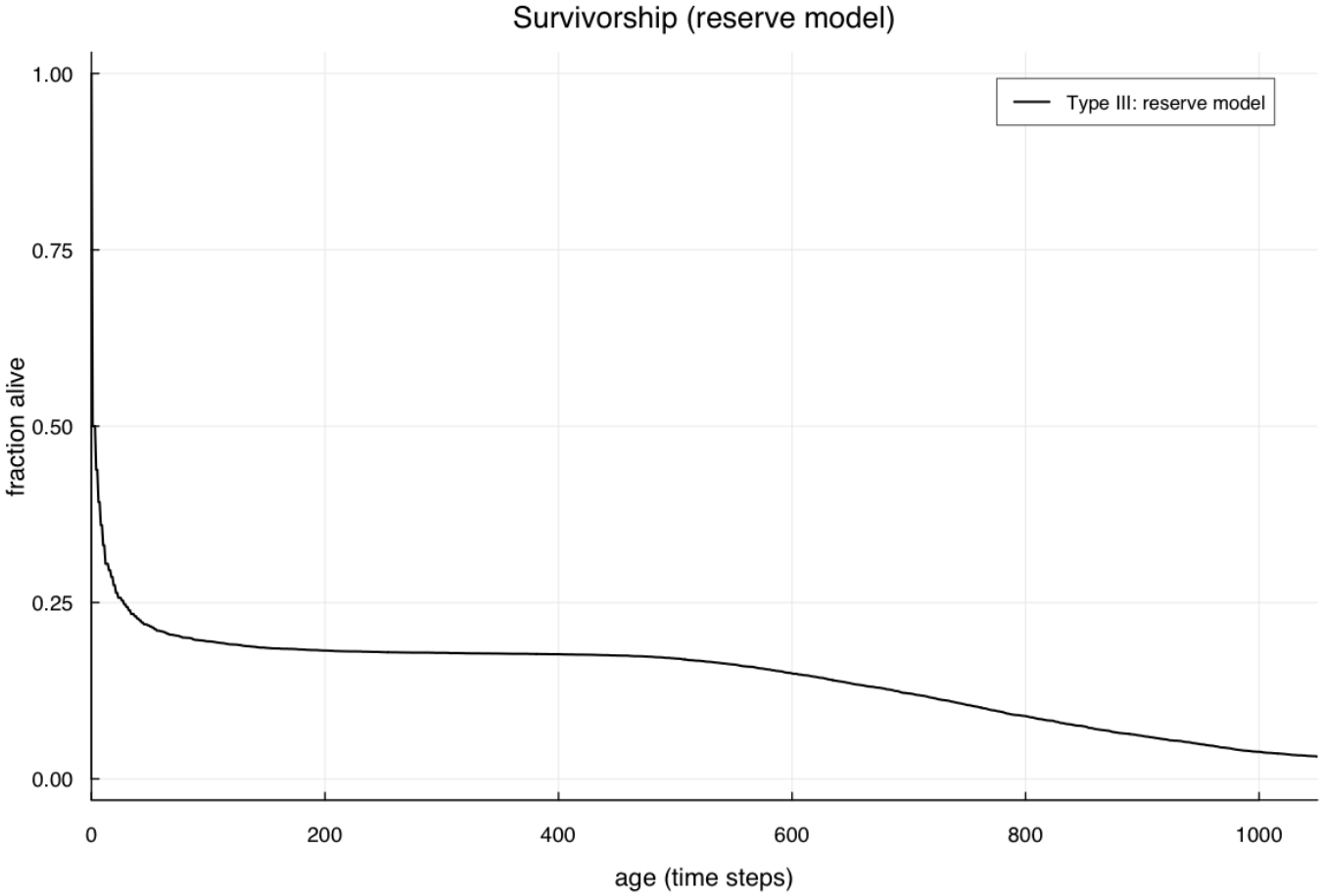
Type III survivorship with health gains before maturity and a hit size of *δ* = 0.01. The black line shows the fraction of the initial cohort alive at each time step.

A consequence of introducing a “carpet” into Medawar’s laboratory is not simply a change in the CV of ages at death, but the emergence of phenotypic variation relevant to mortality. Environmental buffering may reduce mortality whilst increasing its dependence on individual health. Although stochastic damage generates variation in health, mortality selectively removes individuals with insufficient health reserve. This illustrates how selective mortality changes the composition of a surviving cohort (Vaupel and Yashin, 1985). The distribution of health amongst those remaining is consequently a product of both processes (Figure 4). For a given probability of damage, the model shows that increasing the number of knocks required for death reduces the relative variation in lifespan, as shown in Equation (10). The emergence of a Type I survivorship curve does not depend upon change in the stochastic nature of environmental hazards, rather it is the buffering of individuals against these hazards that changes their risk of death. This distinction becomes particularly apparent within the simulated Type III population, where the consequences of a knock change throughout an individual’s life, despite the knocks themselves being age independent.

**Figure 4.**
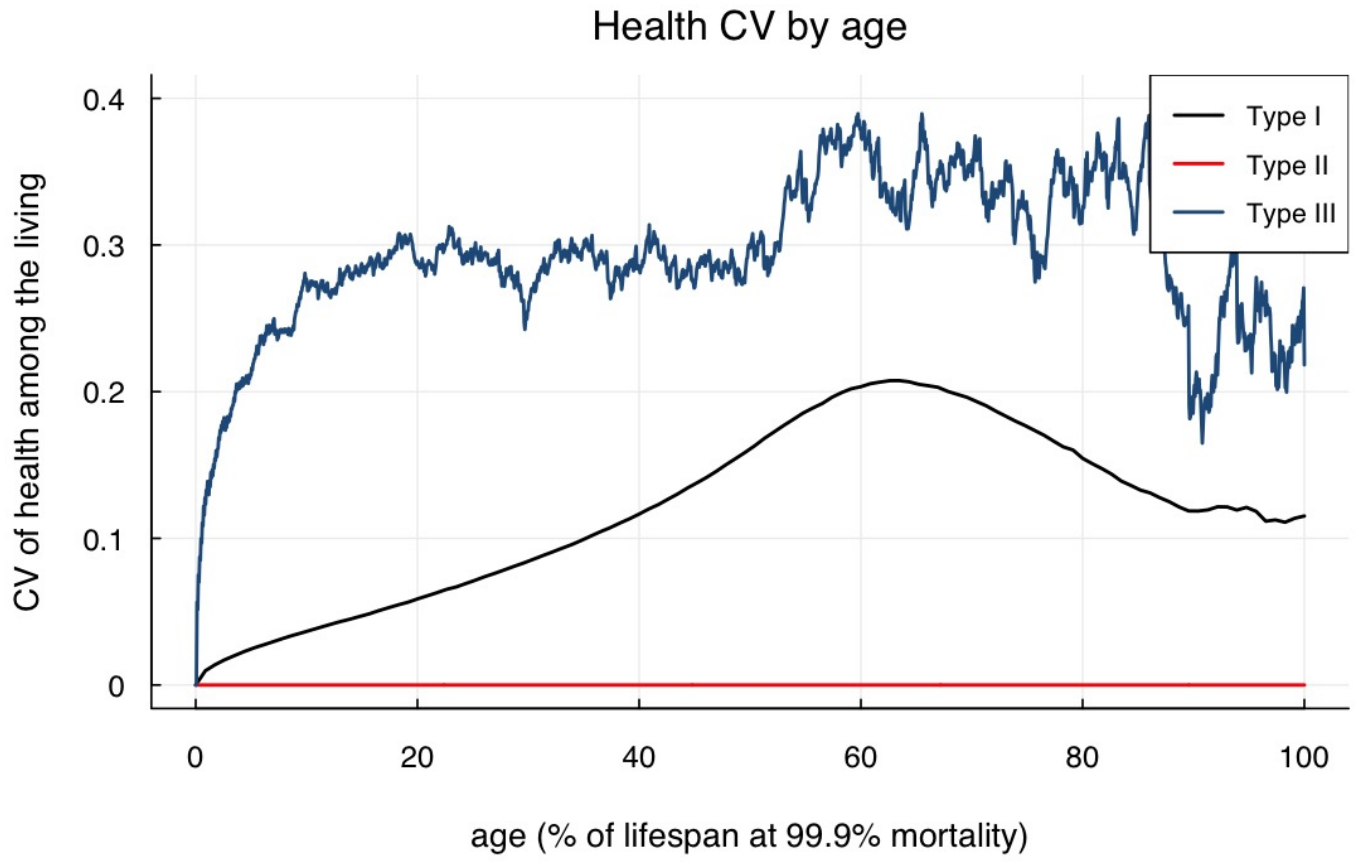
The coefficient of variation in health (standard deviation divided by mean health) among individuals alive at the same age. Black, red and blue show Types I, II and III. Each age axis is scaled to the age by which 99.9% of that cohort had died.

During infancy, a Type III individual starts close enough to *q*_*e*_ that a single hit is fatal. At maturity, the same hit uses up only a small part of its health reserve. Neither the size of the knock nor the mortality threshold need change for its effect to change.

Does an individual in better health necessarily have a longer life expectancy? Increasing *δ* from 0.01 to 0.013 changes the expected health gain of an immature individual from 0.001 to an expected loss of 0.0005 health units per step, away from the upper health limit (Equation (12)). The reversal in covariance between health and remaining lifespan amongst immature individuals at the three later checkpoints suggests that this relationship depends on the balance between health gains and losses (Figure 5). One possible explanation is that healthier, immature individuals are closer to maturity, at which point gains in health stop. Following the increased *δ*, the pooled CV of age at death was 4.30 across the 20 larger-hit runs. Most died early and a few lived much longer, giving rise to considerable variation in lifespan without a second concentration of late deaths.

**Figure 5.**
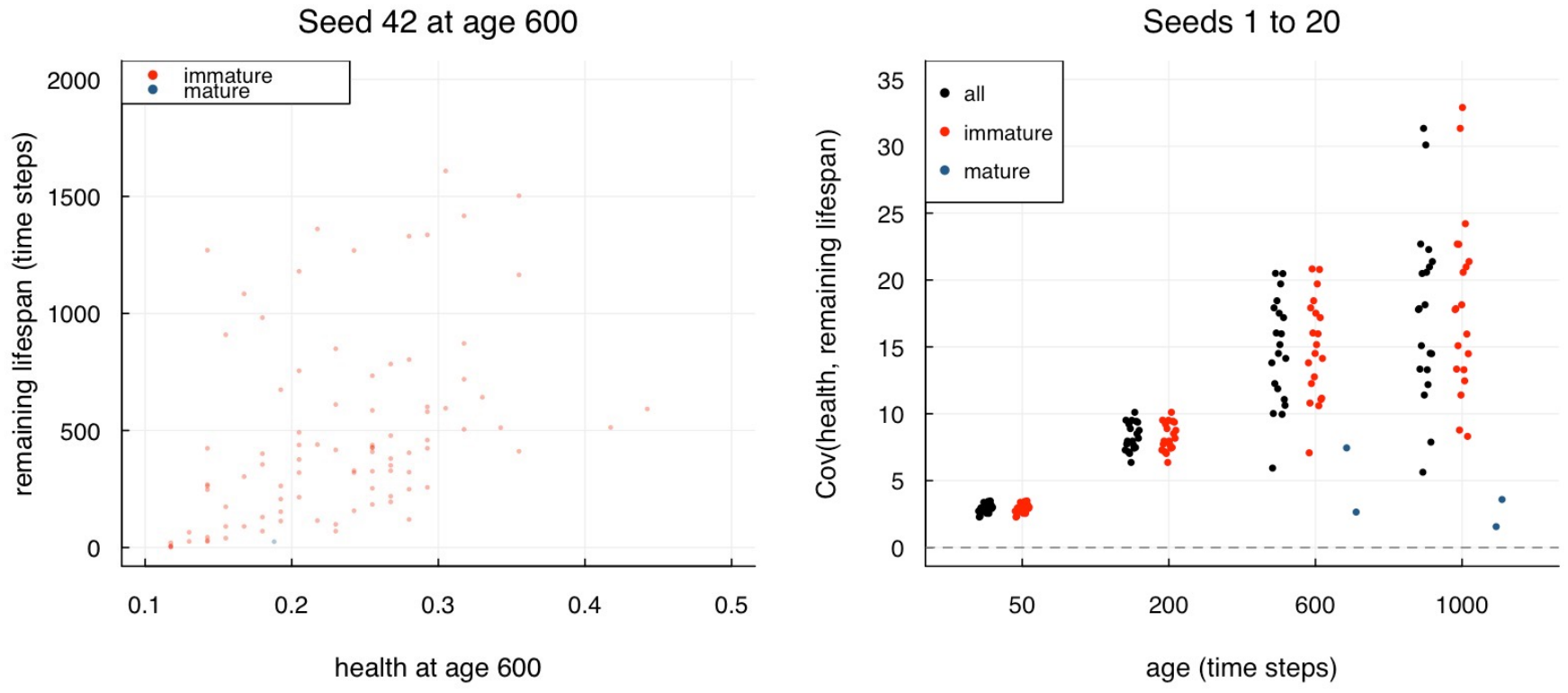
Health and remaining lifespan in the larger-hit Type III simulation. Left, each dot pairs health at simulation step 600 with remaining lifespan for an immature (red) or mature (blue) individual in the run with seed 42. Only one of the 92 survivors was mature. The health values in the left panel and covariances in the right panel are plotted in the original simulation units. Multiply either by two to obtain the value on the health scale used in the text. Within the right panel, each dot gives the covariance for one run at the step shown, for all survivors (black), immature survivors (red) or mature survivors (blue). A group needs at least two individuals to contribute a covariance.

Extending Medawar’s test tube example to a Type III scenario, if every test tube within a cohort cools to ‘room temperature’, matures at the same time and requires many subsequent knocks to break, their ages at breaking can be relatively concentrated. Conversely, variation in the age at which they ‘cool’ disperses their ages at breaking. The simulation showed that age at maturity varied much more than the life expectancy. Amongst 87 of 200, 000 individuals who reached maturity, the mean remaining life span was 123 steps, with an expected 124 steps (Figure 6). Despite their different ages and damage histories, individuals who reached maturity had the same expected remaining lifespan under the model, consistent with the weak correlation between age at maturity and remaining lifespan (*r* = 0.018). Variation in the timing of maturity may therefore obscure what would otherwise resemble a latter Type I pattern of survivorship amongst mature individuals leading up to mortality. Two individuals of the same age can include one individual a single hit away from death and another being several hits away. Two individuals may also reach the same state of health at quite different ages. Each of these scenarios can affect the distribution of ages at death.

**Figure 6.**
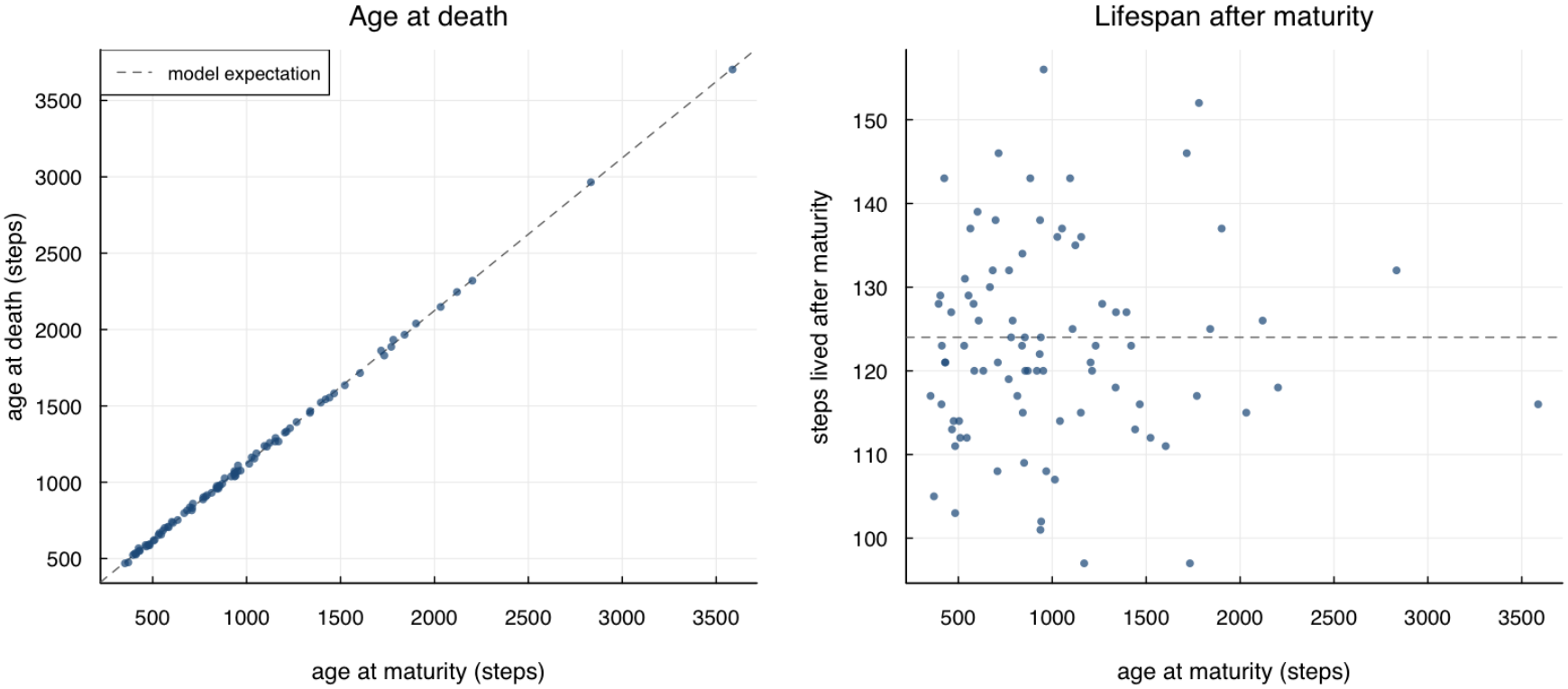
The same 87 individuals shown on two clocks. Each dot gives age at maturity and either age at death (left) or steps lived after maturity (right). The dashed lines show the model expectation of 124 more steps from maturity.

Attempting to fit our mortality models to empirical populations illustrates the difficulty of distinguishing the alternative scenarios from survivorship data alone. For *Phlox drummondii*, similar fitted survivorship curves were obtained from different estimates of starting health (Figure 7). However, the two chains explored different regions of parameter space, limiting what can be inferred about convergence and the underlying parameter values (Vehtari et al., 2021). Although two sets of parameter values may describe similar survivorship curves, the constituent individuals need not be in similar states of health. Observations of population health variance throughout life may therefore help distinguish between the scenarios that give rise to similar survivorship curves. The model therefore illustrates that a departure from an idealised curve does not necessarily indicate a change in the underlying mechanism of ageing manifest as mortality alone.

**Figure 7.**
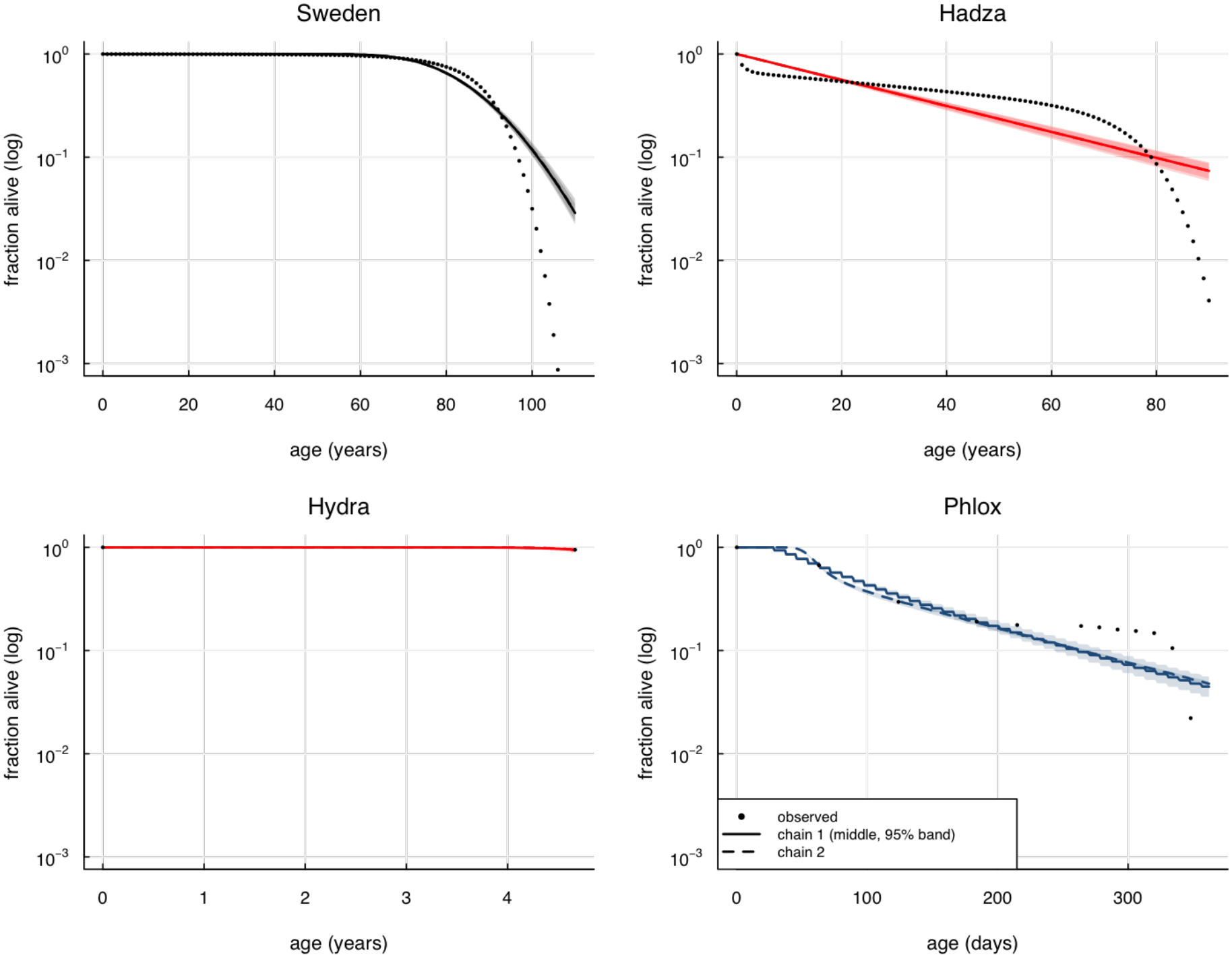
Dots show the survival values used for fitting, including the reconstructed Swedish and Hadza curves. At each age, the solid line shows median fitted survival from chain 1 and the dashed line shows the median from chain 2. Shading covers the middle 95% of its fitted values. The vertical axis is logarithmic. Ages are in years except for Phlox (days). Data sources are Statistics Sweden (2026, 2023 women), Gurven and Kaplan (2007, Eq. 2 and Table 2), Schaible et al. (2015, Table 1, cohort P1) and Leverich and Levin (1979, Table 1).

However, rather than simply describing variation in biological characteristics, it may be of interest to understand how covariances arise between relevant demographic variables. Returning to an evolutionary perspective, we assumed throughout that all offspring within a population begin life with identical health. Variation in parental investment may, however, introduce differences in reserve before individuals encounter environmental hazards. For example, egg size is associated with several measures of offspring quality in birds (Krist, 2011).

Having considered the relationship between variation in health and survival, a natural extension would be to consider reproduction. If health can influence the survival of an individual, to what extent might it also influence its reproductive output? Equally, how might the allocation of resources to reproduction influence the health of both the individual and its offspring? Whilst we have concerned ourselves here with the plasticity of survivorship, its relationship with reproductive behaviour remains to be explored.

In short, variation in lifespan may not reflect variation in health.

## References

Drew M. Altschul, William D. Hopkins, Elizabeth S. Herrelko, Miho Inoue-Murayama, Tetsuro Matsuzawa, James E. King, Stephen R. Ross, and Alexander Weiss. Personality links with lifespan in chimpanzees. eLife, 7:e33781, 2018. doi: 10.7554/eLife.33781.

Anne M. Bronikowski, Jeanne Altmann, Diane K. Brockman, Marina Cords, Linda M. Fedigan, Anne Pusey, Tara Stoinski, William F. Morris, Karen B. Strier, and Susan C. Alberts. Aging in the natural world: Comparative data reveal similar mortality patterns across primates. Science, 331(6022):1325–1328, 2011. doi: 10.1126/science.1201571.

Judy Che-Castaldo, Kristin Havercamp, Koshiro Watanuki, Tetsuro Matsuzawa, Satoshi Hirata, and Stephen R. Ross. Comparative survival analyses among captive chimpanzees (Pan troglodytes) in america and japan. PeerJ, 9:e11913, 2021. doi: 10.7717/peerj.11913.

Edward S. Deevey, Jr. Life tables for natural populations of animals. The Quarterly Review of Biology, 22(4):283–314, 1947. doi: 10.1086/395888.

Michael Gurven and Hillard Kaplan. Longevity among hunter-gatherers: A cross-cultural examination. Population and Development Review, 33(2):321–365, 2007. doi: 10.1111/j.1728-4457.2007.00171.x.

W. K. Hastings. Monte Carlo sampling methods using Markov chains and their applications. Biometrika, 57(1):97–109, 1970. doi: 10.1093/biomet/57.1.97.

Thomas B. L. Kirkwood. Evolution of ageing. Nature, 270(5635):301–304, 1977. doi: 10.1038/270301a0.

Thomas B. L. Kirkwood and Steven N. Austad. Why do we age? Nature, 408(6809):233–238, 2000. doi: 10.1038/35041682.

Hope Klug and Michael B. Bonsall. Life history and the evolution of parental care. Evolution, 64(3):823–835, 2010. doi: 10.1111/j.1558-5646.2009.00854.x.

Miloš Krist. Egg size and offspring quality: a meta-analysis in birds. Biological Reviews, 86(3): 692–716, 2011. doi: 10.1111/j.1469-185X.2010.00166.x.

W. J. Leverich and D. A. Levin. Age-specific survivorship and reproduction in Phlox drummondii. The American Naturalist, 113(6):881–903, 1979. doi: 10.1086/283443. Values transcribed from the NIMBioS teaching table, which groups the last zero count at day 362.

Ting Li and James J. Anderson. The vitality model: A way to understand population survival and demographic heterogeneity. Theoretical Population Biology, 76(2):118–131, 2009. doi: 10.1016/j.tpb.2009.05.004.

Robert H. MacArthur and Edward O. Wilson. The Theory of Island Biogeography. Princeton University Press, Princeton, NJ, 1967.

Peter B. Medawar. An Unsolved Problem of Biology. H. K. Lewis, London, 1952.

Andrew D. J. Overall and Richard G. A. Faragher. Population type influences the rate of ageing. Heredity, 123(2):273–282, 2019. doi: 10.1038/s41437-019-0187-1.

F. M. Padilla and F. I. Pugnaire. Rooting depth and soil moisture control mediterranean woody seedling survival during drought. Functional Ecology, 21(3):489–495, 2007. doi: 10.1111/j.1365-2435.2007.01267.x.

Eric R. Pianka. On r- and K-selection. The American Naturalist, 104(940):592–597, 1970. doi: 10.1086/282697.

Kenneth Rockwood, Xiaowei Song, and Arnold Mitnitski. Changes in relative fitness and frailty across the adult lifespan: evidence from the Canadian National Population Health Survey. CMAJ, 183(8):E487–E494, 2011. doi: 10.1503/cmaj.101271.

Ralf Schaible, Alexander Scheuerlein, Maciej J. Dańko, Jutta Gampe, Daniel E. Martínez, and James W. Vaupel. Constant mortality and fertility over age in Hydra. Proceedings of the National Academy of Sciences, 112(51):15701–15706, 2015. doi: 10.1073/pnas.1521002112.

Statistics Sweden. Life table by sex, age, observations and year. Statistical Database, table TAB2542, 2026. Updated 24 March 2026. Accessed 14 November 2026. View table.

Stephen C. Stearns. The Evolution of Life Histories. Oxford University Press, Oxford, 1992. ISBN 9780198577416. doi: 10.1093/oso/9780198577416.001.0001.

Morgane Tidière, Jean-Michel Gaillard, Vérane Berger, Dennis W. H. Müller, Laurie Bingaman Lackey, Olivier Gimenez, Marcus Clauss, and Jean-François Lemaître. Comparative analyses of longevity and senescence reveal variable survival benefits of living in zoos across mammals. Scientific Reports, 6:36361, 2016. doi: 10.1038/srep36361.

James W. Vaupel and Anatoli I. Yashin. Heterogeneity’s ruses: Some surprising effects of selection on population dynamics. The American Statistician, 39(3):176–185, 1985. doi: 10.1080/00031305.1985.10479424.

Aki Vehtari, Andrew Gelman, Daniel Simpson, Bob Carpenter, and Paul-Christian Bürkner. Rank-normalization, folding, and localization: an improved R̂ for assessing convergence of MCMC. Bayesian Analysis, 16(2):667–718, 2021. doi: 10.1214/20-BA1221.

John R. Wilmoth and Shiro Horiuchi. Rectangularization revisited: variability of age at death within human populations. Demography, 36(4):475–495, 1999. doi: 10.2307/2648085.

