## Appendix for "How stochastic damage and juvenile growth shape Type I, II and III survivorship"

**Model parameters** For the damage model we fit the fatal hit count $k$ (1 to 200) and the probability $q$ of a hit at each of 20 chances a year. Survival is the chance of having taken fewer than $k$ hits by that age. For Phlox we follow the chance of occupying each possible health state, one day at a time. We fit four quantities: the hit probability, starting health $z_0 = (H_0 - q_e)/(H_{\max} - q_e)$, and the sizes of a hit and a gain as fractions of that same health range. A starting value of zero is at the death threshold and one is at full health.

**Likelihood function:** If the model predicts survival falls from 0.8 to 0.7 between two ages, it assigns a probability of 0.1 to dying in that interval. Each observed death there contributes $\log(0.1)$ to the score. We do this for every interval and include the probability of surviving to the last age for everyone still alive then. For counts this is the multinomial log-likelihood up to a constant. We use the same score for the reconstructed Swedish and Hadza curves.

**Prior distributions:** We gave the hit probability a $\mathrm{Beta}(1, 3)$ prior, which allows values between zero and one and gives more weight to lower probabilities. For Phlox we gave $z_0$ the same prior to allow for seeds starting close to the threshold. For the size of a hit or gain we centred the prior on 0.03 of the health range, with a standard deviation of 1.76 on the natural log scale. This lets the size vary several-fold in either direction. In the damage model we applied that normal weight to $\log(1/k)$ for each possible hit count.

**Metropolis–Hastings sampling:** We ran two random-walk Metropolis–Hastings chains per population, each for 10,000 steps. Each step proposes a nearby set of values. Its chance of being kept depends on the likelihood and prior at the proposed and current values. Changes in the fatal hit count are rounded to integers. Hit and gain sizes in the Phlox model move on the log scale, and probabilities and $z_0$ move on the logit scale, with the change of scale accounted for in the acceptance calculation. The R code below gives the initial values, proposal scales, and random seeds. We discarded the first 5,000 steps in each chain. From the rest we took 200 evenly spaced sets per chain and drew the curves in Figure 7.

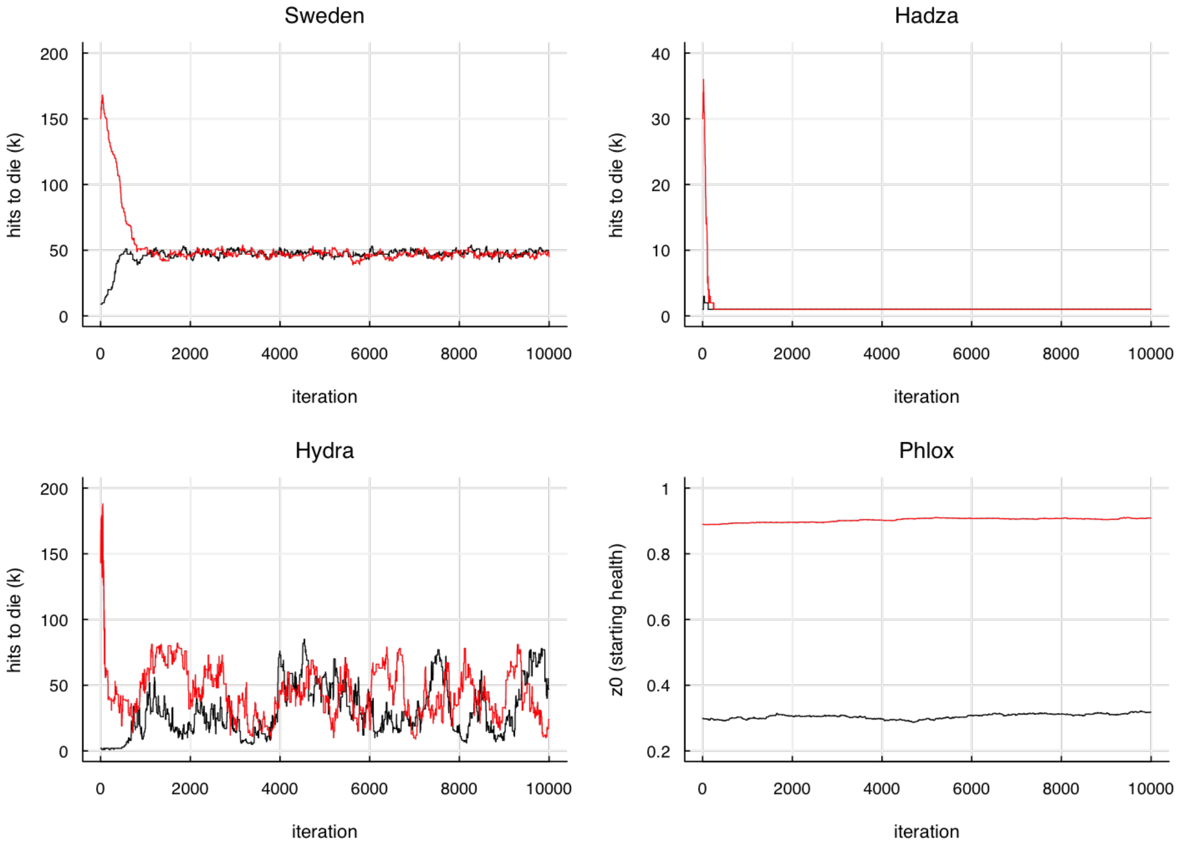


Figure A1: Two chains for each population. Black shows chain 1 and red shows chain 2. Each trace follows the sampled value across iterations. For Sweden, the Hadza and Hydra the vertical axis is the number of hits needed to die. For Phlox it is starting health as a fraction of the range above the death threshold.

For Phlox we deliberately started the chains far apart ($z_0 = 0.30$ and $0.89$). Their medians stayed apart at 0.31 and 0.91. The shaded bands in Figure 7 describe the values explored by each chain. With the chains in different regions we cannot use either band as a complete account of uncertainty.

### R code

The three blocks below run in order in base R.

#### Accumulated damage

The same process gives Type I with $k = 80$, $q = 0.048$ and Type II with $k = 1$, $q = 0.0006$.

```r
m <- 20L

simulate_damage <- function(k, q, n = 10000L, years = 3000L) {
  hits <- integer(n)
  living <- seq_len(n)
  survival <- c(1, numeric(years))

  for (age in seq_len(years)) {
    if (!length(living)) break
    hits[living] <- hits[living] + rbinom(length(living), m, q)
    living <- living[hits[living] < k]
    survival[age + 1L] <- length(living) / n
  }
  survival
}

set.seed(1)
damage <- simulate_damage(k = 80L, q = 0.048)
```

#### Type III extension

Each tube starts at the same health. A hit-free step adds health while the tube is immature.

```r
qe <- 0.2
Hmax <- 1.0

simulate_type_iii <- function(delta, n = 10000L, steps = 8000L,
                              q = 0.5, H0 = 0.21, R = 0.012) {
  health <- rep(H0, n)
  mature <- rep(FALSE, n)
  living <- seq_len(n)
  survival <- c(1, numeric(steps))

  for (age in seq_len(steps)) {
    if (!length(living)) break
    hit <- rbinom(length(living), 1L, q)
    health[living] <- pmin(Hmax, health[living] +
      R * (1L - hit) * (!mature[living]) - delta * hit)
    mature[living] <- mature[living] | (health[living] >= Hmax)
    living <- living[health[living] > qe]
    survival[age + 1L] <- length(living) / n
  }
  survival
}

set.seed(42)
type_iii <- simulate_type_iii(delta = 0.013) # Use 0.01 for Figure 3.
```

#### MCMC

Put the three CSV files in the working directory. The code runs two chains per population and keeps the second half of each chain.

```r
sweden <- read.csv("sweden_life_table.csv")
sweden <- subset(sweden, sex == "women" & year == 2023)
hadza <- read.csv("hadza_siler.csv")
phlox <- read.csv("phlox_drummondii.csv")

observed <- list(
  Sweden = data.frame(age = sweden$age_years,
```

```r
                      alive = sweden$alive_per_100000 / 100),
  Hadza = data.frame(age = hadza$age_years, alive = 706 * hadza$survival),
  Hydra = data.frame(age = c(0, 56 / 12), alive = c(115, 109)),
  Phlox = data.frame(age = phlox$age_days, alive = phlox$alive)
)

score <- function(survival, alive) {
  counts <- c(-diff(alive), tail(alive, 1L))
  probabilities <- c(-diff(survival), tail(survival, 1L))
  sum(counts * log(pmax(probabilities, 1e-12)))
}

reserve_survival <- function(H0, delta, R, q, steps) {
  immature <- 1
  # Mature states count hits since maturity.
  mature <- numeric(ceiling((Hmax - qe) / delta) + 1L)
  dead <- Hmax - (seq_along(mature) - 1L) * delta <= qe
  survival <- c(1, numeric(steps))

  for (age in seq_len(steps)) {
    immature <- c(immature * (1 - q), 0) + c(0, immature * q)
    mature <- mature * (1 - q) + c(0, head(mature, -1L)) * q
    hits <- 0:age
    health <- H0 + (age - hits) * R - hits * delta
    ready <- health >= Hmax
    mature[1L] <- mature[1L] + sum(immature[ready])
    immature[ready | health <= qe] <- 0
    mature[dead] <- 0
    survival[age + 1L] <- sum(immature) + sum(mature)
  }
  survival
}

metropolis <- function(start, propose, log_posterior, seed,
                       iterations = 10000L) {
  set.seed(seed)
  current <- start
  current_score <- log_posterior(current)
  chain <- matrix(NA_real_, iterations, length(start))

  for (i in seq_len(iterations)) {
    candidate <- propose(current)
    candidate_score <- log_posterior(candidate)
    if (is.finite(candidate_score) &&
        log(runif(1L)) < candidate_score - current_score) {
      current <- candidate
      current_score <- candidate_score
    }
    chain[i, ] <- current
  }
  chain
}

fit_damage <- function(data, start, step, seed) {
  log_posterior <- function(theta) {
    k <- theta[1L]
    if (k < 1L || k > 200L) return(-Inf)
    q <- plogis(theta[2L])
    survival <- pbinom(k - 1L, round(m * data$age), q)
    prior <- dbeta(q, 1, 3, log = TRUE) +
      dnorm(log(1 / k), log(0.03), 1.76, log = TRUE)
    score(survival, data$alive) + prior + log(q * (1 - q))
  }
  propose <- function(theta) {
    jump <- rnorm(2L, sd = step)
    theta + c(round(jump[1L]), jump[2L])
  }

  chain <- metropolis(c(start[1L], qlogis(start[2L])),
                      propose, log_posterior, seed)
  colnames(chain) <- c("k", "q")
  chain[, "q"] <- plogis(chain[, "q"])
  chain
```

```r
}

fit_phlox <- function(data, start, seed) {
  health_range <- Hmax - qe
  log_posterior <- function(theta) {
    z0 <- plogis(theta[1L])
    sizes <- exp(theta[2:3])
    q <- plogis(theta[4L])
    survival <- reserve_survival(qe + z0 * health_range,
                                 sizes[1L] * health_range,
                                 sizes[2L] * health_range, q, max(data$age))
    prior <- dbeta(z0, 1, 3, log = TRUE) + dbeta(q, 1, 3, log = TRUE) +
      sum(dnorm(log(sizes), log(0.03), 1.76, log = TRUE))
    score(survival[data$age + 1L], data$alive) + prior +
      log(z0 * (1 - z0)) + log(q * (1 - q))
  }
  propose <- function(theta) theta + rnorm(4L, sd = 0.004)

  theta <- c(qlogis(start[1L]), log(start[2:3]), qlogis(start[4L]))
  chain <- metropolis(theta, propose, log_posterior, seed)
  colnames(chain) <- c("z0", "d", "r", "p_damage")
  chain[, c(1L, 4L)] <- plogis(chain[, c(1L, 4L)])
  chain[, 2:3] <- exp(chain[, 2:3])
  chain
}

damage_starts <- list(
  Sweden = rbind(c(10, 0.005), c(150, 0.2)),
  Hadza = rbind(c(1, 0.01), c(30, 0.05)),
  Hydra = rbind(c(2, 0.001), c(150, 0.5))
)
damage_steps <- rbind(Sweden = c(2, 0.05), Hadza = c(1, 0.05),
                      Hydra = c(8, 0.4))

populations <- names(damage_starts)
chains <- setNames(vector("list", length(populations)), populations)
for (population in populations) {
  chains[[population]] <- lapply(1:2, function(j) {
    fit_damage(observed[[population]], damage_starts[[population]][j, ],
               damage_steps[population, ], seed = j)
  })
}

phlox_starts <- rbind(c(0.30, 0.0104, 0.0793, 0.91),
                      c(0.89, 0.0434, 0.0371, 0.479))
chains$Phlox <- lapply(1:2, function(j) {
  fit_phlox(observed$Phlox, phlox_starts[j, ], seed = j)
})

draws <- lapply(chains, function(population) {
  lapply(population, function(chain) tail(chain, nrow(chain) %/% 2L))
})
```
